# Unraveling HupA-RaiZ RNA Duplex Recognition and Stabilization by ProQ Using Molecular Dynamics and Enhanced Sampling Simulations

**DOI:** 10.64898/2026.12.08.772135

**Authors:** Shilpi Singh, Sachin Singh, Tanmay Dutta, Tarak Karmakar

## Abstract

The FinO-domain protein ProQ facilitates the interaction of the small RNA RaiZ with its target mRNA - HupA. It helps in the formation of ProQ-HupA-RaiZ ternary complex that inhibits the loading of the ribosomal 30S subunit, thus disrupting the production of HU-alpha protein in bacteria. However, the molecular mechanisms underlying this process and the formation of the HupA-RaiZ duplex in isolation remain to be elucidated. In the present study, we combine microsecond long unbiased molecular dynamics with on-the-fly probability based enhanced sampling (OPES) explore method to first investigate HupA-RaiZ duplex formation mechanism, followed by the binding of HupA-RaiZ duplex with ProQ. Free energy surface (FES) shows, the partially opened duplex with frayed ends occurs predominantly. Subsequently, our multiple replica simulations reveal spontaneous binding of the HupA—RaiZ duplex with the ProQ forming a stable ProQ-HupA-RaiZ ternary complex. Interestingly, upon binding of the duplex to ProQ the number of base pairs formed in between HupA and RaiZ remains nearly unchanged; however, the geometry of the HupA-RaiZ duplex backbone RMSD decreases with reduced fluctuation at the frayed ends base pairs. Further, using OPES-explore we identified the formation mechanism of the ProQ-HupA-RaiZ ternary complex, which reveals that binding happens in two stages. Initially, the duplex approaches the electropositive surface of ProQ and enters the binding site. In the second step, the distance between ProQ and HupA-RaiZ duplex shows small change, but the contact count nearly doubles. This bound conformation exhibits the largest number of interacting interface residues, involving Phe53, Gln54, Arg72, Arg76, Thr79, Leu85, and Tyr86. Notably, this configuration closely resembles the binding arrangement observed in the spontaneous association simulations, further supporting the specificity of the HupA–RaiZ duplex interaction with the ProQ surface.

## Introduction

Gene expression is governed by the same fundamental principles in all domains of life, from a single bacterial cell to a multicellular organism such as a human. As formulated in the central dogma, genetic information stored in DNA is transcribed into messenger RNA (mRNA), which is then translated into proteins, the molecules that carry out most of the functions essential to cellular survival. ^1^ However, bacteria heavily depend on a rapid mechanism of post-transcriptional regulation, ^2^ which helps them adjust to a changing environment far more quickly than transcriptional control could facilitate. The major drivers of this post-transcriptional layer are small non-coding RNAs, or sRNAs,^3^ which regulate gene expression by base-pairing with complementary sequences on target mRNAs.^4^ Depending on where and how they bind, this pairing can either facilitate or inhibit translation or push the mRNA toward degradation altogether. ^5,6^

Bacterial sRNAs are broadly divided into two categories, cis-encoded and trans-encoded, according to the genomic relationship between each sRNA and its target mRNA. Cis-encoded sRNAs are transcribed from the same genomic locus as their target mRNA, but on the opposite strand;^7^ consequently, they show perfect or near-perfect complementarity with the target mRNA and strong binding. The other type, trans-encode sRNA, however, is transcribed from a different place on the chromosome than its target mRNA and therefore has only partial or imperfect complementarity.^2^ This difference leads to weak binding, and an external protein is required to stabilise it. Proteins which are essential for stabilising RNA and facilitating stable interaction with the target mRNA are called RNA chaperones.

In bacteria, one of these extensively characterized matchmaker proteins that promote sRNA–mRNA base pairing is Hfq. It is an abundant RNA-binding protein (RBP) that acts as an RNA chaperone, it helps in stabilising base pairing between sRNAs and their target mRNAs. ^8^ It was first widely studied as an RBP for many years and is known to be a primary, almost exclusive facilitator of sRNA-mediated regulation. However, recent studies using Grad-seq,^9^ RIP-seq,^10^ and CLIP-seq^11^ identified a new RNA chaperone protein, ProQ, previously identified as an osmoregulatory factor obligatory for the expression of proline transporter protein ProP in *Escherichia coli*. It is a conserved RNA binding protein of the FinO family, widely distributed across *α*, *β*, and *γ*-proteobacteria. ^12^ ProQ is associated with many cellular transcripts, including many sRNAs. ^9,11,13^ Structurally, it mainly consists of one NTD and a CTD connected by a highly flexible linker region ^14^ (Figure 1a). However,its RNA binding capacity has been less investigated.^15^ In recent work, we examined the RNA-binding behaviour of ProQ using MD simulations and enhanced sampling.^16^

**Figure 1:**
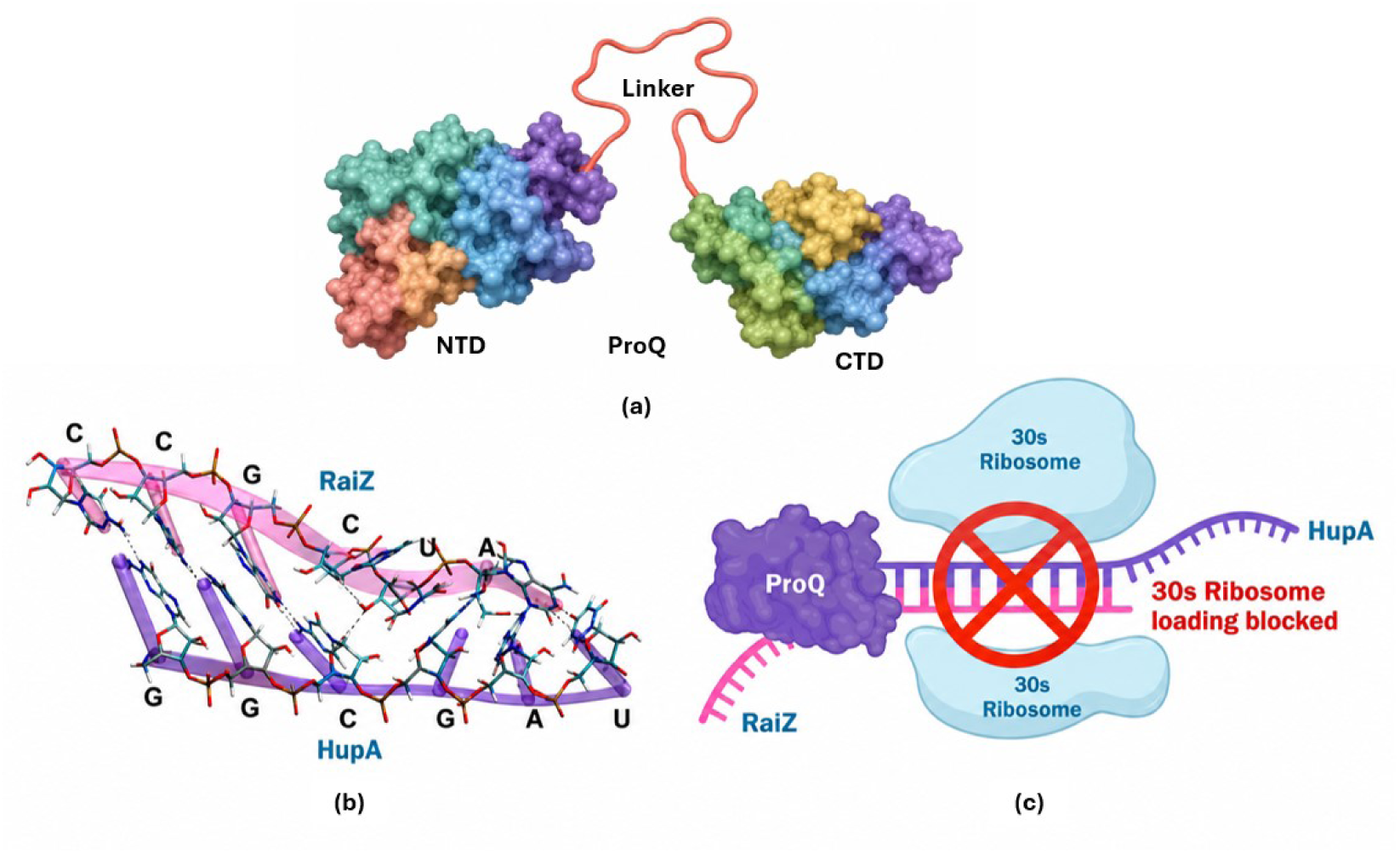
ProQ dependent repression of HupA translation by RaiZ. (a) ProQ structure, consisting N-terminal domain (NTD), C-terminal domain (CTD) connecting with flexible linker. (b) The six–base-pair HupA–RaiZ duplex studied here: HupA (purple) G115–U120 paired with RaiZ (pink) A133–C138, giving bp1–bp6 as G115·C138, G116·C137, C117·G136, G118·C135, A119·U134 and U120·A133. (c) Pairing occurs within the HupA translation initiation region, so the HupA-RaiZ duplex bound by ProQ, occludes the ribosome-binding site and prevents the 30s ribosome loading

ProQ plays a crucial role in one of the well-studied regulatory systems in *E.coli* involving sRNA RaiZ and its target mRNA HupA. RaiZ represses the translation of HupA by base-pairing with the ribosome binding site and form HupA-RaiZ duplex like structure (Figure 1b), which blocks the loading of 30S subunit of the ribosome onto the mRNA. This makes the ribosome unable to access the Shine-Dalgarno sequence, which encodes for the nucleoid-associated protein HU-*α* and prevents translation initiation^17^ (Figure 1c). However, RNA-RNA interactions between this kind of duplex are often transient and structurally unstable, particularly when the complementary regions are short or flanked by flexible sequences. As a result, the formation of a stable duplex depends on the assistance of RNA binding proteins that act as molecular chaperones. ^18^ ProQ has emerged as an important RNA binding protein with a distinct mode of action compared to other well-known chaperones such as Hfq.^8,13,18^ It preferentially binds to structured and GC-rich RNA regions and stabilises RNA conformations, thereby facilitating RNA–RNA interactions.^11,19^ Structural and biochemical studies have shown that ProQ plays a critical role in maintaining RNA integrity and promoting regulatory complex formation across a wide range of targets. Despite these advances, the detailed molecular mechanisms by which ProQ assists the HupA-RaiZ duplex formation remain incompletely understood.

In this work, we investigate the molecular mechanism of HupA-RaiZ duplex formation and characterize the associated free-energy landscape using on-the-fly probability enhanced sampling (OPES) explore simulations^20^ combined with deep-learning-based collective variables.^21^ Subsequently, using long-timescale MD and OPES simulations,^22^ we investigate the binding of HupA-RaiZ duplex to ProQ N-terminal domain (NTD) and characterize the dynamic stability of the ProQ-HupA-RaiZ ternary complex. These simulations allow us to assess the structural stability of the ternary complex and elucidate the role of ProQ in stabilizing RNA–RNA interactions.

## Methods

### Sequence retrieval and conservation analysis

The RaiZ and HupA sequences were taken from the *E. coli* K-12 MG1655 genome (NC_000913.3).^23^ RaiZ is the 3*^′^* end of the *raiA* mRNA (162 nt). The HupA sequence comprises the 273-nt coding sequence and 12 nt of 5′UTR. The RaiZ–HupA interaction was first characterised in *Salmonella enterica*,^17^ so we tested whether the same region is conserved in *E. coli*. Both sequences were compared with the *S. enterica* serovar Typhimurium LT2 genome (NC_003197.2) using BLASTn. ^24,25^ RaiZ aligned over its full length with 92.0% identity (*E* = 9 × 10^−62^), and HupA with 95.4% identity (*E* = 8 × 10^−129^) (Figure S1). The six-nucleotide pairing site (RaiZ A133–C138 and HupA G115–U120) is identical in both species. The interaction is therefore likely to be conserved, and an *E.coli* model is appropriate for this study.

### Prediction of the RaiZ–HupA pairing site

Secondary structures of the full-length transcripts (RaiZ, 162 nt; *hupA* mRNA, 273 nt) were predicted with RNAfold from the ViennaRNA package, ^26^ which uses a nearest-neighbour thermodynamic model^27^ and returns the minimum-free-energy structure and base-pair probabilities.^28^ Three-dimensional models of both RNAs were built with RNAComposer. ^29^ We then searched both RNAs for single-stranded regions and tested whether they could form Watson–Crick pairs with each other. This identified a six-nucleotide complementary stretch: HupA G115–U120 and RaiZ A133–C138. The six pairs are denoted bp1–bp6 (G115·C138, G116·C137, C117·G136, G118·C135, A119·U134 and U120·A133; Figure 1b).

### Docking of the HupA-RaiZ duplex

The two six-nucleotide strands were docked with HADDOCK 2.4.^30,31^ We used the standard three-stage protocol: rigid-body docking, semi-flexible refinement and final refinement in water. Poses were ranked by HADDOCK score, electrostatic energy and cluster size, and the best pose from the largest cluster was taken as the starting duplex.

### Iterative refinement of the HupA-RaiZ duplex structure

In unbiased simulations, the docked pose was not stable: inter-strand base-pair hydrogen bonds repeatedly formed and broke. We therefore refined the HupA-RaiZ duplex iteratively. From each run, we selected the frame with the most complete base pairing and used it to start the next run, pairing improved with each iteration. The resulting six-nucleotide HupA-RaiZ duplex was used for all OPES explore simulations. To define the unbound state, we placed the same two strands 4–6 nm apart in an identical box. The bound and unbound states were used to train the machine-learned collective variable described below.

### ProQ and the ternary complex

The ProQ model was taken from the solution structure of the *E.coli* ProQ N-terminal FinO domain (PDB ID 5NB9).^32^ A ternary ProQ–HupA-RaiZ complex can assemble by two routes (Figure S2). In *path A*, ProQ first binds RaiZ, then *hupA* is recruited and base-paired on the protein surface. This is the likely physiological route. In *path B*, the HupA-RaiZ duplex forms first, and ProQ then binds the preformed duplex as a single ligand. We followed path B, using the preformed HupA-RaiZ duplex in all ProQ simulations. We chose it for reasons of timescale. Nucleating six correct Watson–Crick pairs on a protein surface is too slow to observe in unbiased molecular dynamics. With the preformed duplex, binding to ProQ is reached within the accessible simulation time.

We tested whether path B is valid with release simulations, which start from the path A state. HupA was pulled away from the HupA-RaiZ duplex while RaiZ remained bound to the ProQ surface. HupA was then released and left free to re-associate with RaiZ in the presence of ProQ. In these runs HupA returned towards the inter-strand separation of the preformed duplex (Figure S3) and occupied the same ProQ surface as in the path A complexes. Thus, when recruited onto ProQ-bound RaiZ, HupA reaches an arrangement similar to that obtained by path A. Path B reaches it at much lower computational cost.

For spontaneous binding, preformed HupA-RaiZ duplex was placed at twelve different positions and random orientations around ProQ, at centre-of-mass separations of 3.3–10.5 nm between ProQ and HupA-RaiZ duplex. In all twelve systems, the duplex was placed far enough from ProQ, no ProQ–RNA contacts were present at the start of any run. So, any ProQ–HupA-RaiZ complex (ternary complex) observed, formed spontaneously during the simulation.

### Simulation protocol for the production run

All simulations were performed using GROMACS 2021.4^22^ patched with PLUMED 2.8.0.^33,34^ The AMBER99SB*-ILDN force field^35–37^ was used for ProQ, while parmbsc0^38^ with the *χ*OL3 correction^39^ was used for the RNA. The SPC/E water model^40^ was used for solvation, and Na^+^ and Cl^−^ ions^41^ were added to neutralise the systems and to reach a salt concentration of about 0.15 M.

The isolated HupA-RaiZ duplex was placed in a cubic box of edge 7.245 nm containing 12 605 water molecules, 46 Na^+^ and 36 Cl^−^ ions, with a total of 38 281 atoms. The ternary ProQ–HupA-RaiZ system contained 129 503 atoms, comprising 1 885 protein atoms, 384 RNA atoms, 42 328 water molecules, 130 Na^+^ and 120 Cl^−^ ions.

Each system was first energy-minimised using the steepest descent algorithm until the maximum force fell below 1000 kJ mol^−1^ nm^−1^. Further, it was equilibrated for 100 ps at constant volume and 300 K, with the solute restrained and the initial velocities drawn from a Maxwell–Boltzmann distribution. Lastly, a 100 ps equilibration at constant pressure was carried out with the restraints retained. The restraints were removed for the production runs.

The production simulations were performed using the leap-frog algorithm,^42^ and the equations of motion were integrated with a time step of 2 fs. Bonds involving hydrogen atoms were constrained using the LINCS algorithm.^43,44^ The Verlet neighbour list scheme^45^ was used and updated after every ten steps. Long-range electrostatic interactions were treated using the particle-mesh Ewald method^46,47^ with fourth-order interpolation, a grid spacing of 0.16 nm and a real-space cutoff of 1.0 nm. A cutoff of 1.0 nm was also used for the Lennard-Jones interactions, with an analytical long-range correction for energy and pressure. The temperature was maintained at 300 K using the v-rescale thermostat? with a coupling constant of 0.1 ps, and the pressure was maintained at 1 bar using the isotropic Parrinello–Rahman barostat ^48^ with a coupling constant of 2 ps and a compressibility of 4.5 × 10^−5^ bar^−1^. Periodic boundary conditions were applied in all three directions, and the coordinates were saved at 10 ps interval.

### Collective variables

#### Contact descriptors

Twenty inter-strand distances were defined on the HupA-RaiZ duplex. Out of twenty, sixteen (*d*_1_–*d*_16_) connect the donor and acceptor atoms of the six Watson–Crick pairs, and the remaining four (*d*_17_–*d*_20_) connect the backbone phosphorus atoms of the paired nucleotides (Figure S4). Each distance was mapped on to a continuous contact value by the rational switching function.^33^

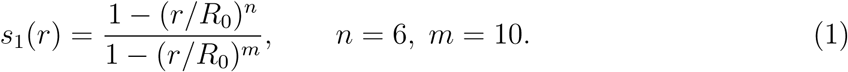

Three sets of contacts with different *R*_0_ values were used. The nine contacts covering the three interior pairs use *R*_0_ = 0.45 nm, a value matched to the hydrogen-bonding range, whereas, *d*_10_–*d*_16_ use values between 0.58 and 2.00 nm and the backbone descriptors between 1.65 and 2.45 nm. These choices of descriptors allow us to incorporate both local (short contacts) and global (mid to long contacts) ordering during duplex formation.

#### Machine-learned collective variable

A single reaction coordinate (*s*_1_) was obtained by Deep Targeted Discriminant Analysis (DeepTDA),^49^ which extends the data-driven discriminant-analysis approach of Bonati *et al.*,^21^ trained to separate bound and unbound reference simulations using the twenty contact descriptors as input. Training used the mlcolvar library^50^ built on PyTorch.^51^ The trained network was evaluated during simulation through the PLUMED PYTORCH_MODEL interface.^33,50^

#### Hydration collective variable

For the HupA-RaiZ duplex, purely geometric descriptors such as the inter-strand contacts did not efficiently sample the two basins, corresponding to the bound and unbound states. Post-processing of these trajectories suggested that solvent reorganization likely plays a crucial role in HupA-RaiZ binding and unbinding. We therefore added a hydration collective variable as the second CV (*s*_2_). For each of the sixteen donor–acceptor pairs, the water oxygens coordinated to the center of mass **R***_i_* of that pair were counted using the same rational switching function with *R*_0_ = 0.30 nm, and the sixteen counts were averaged (*s*_2_):

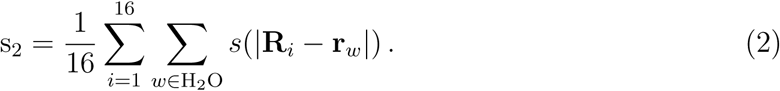

#### Collective variables for the ternary complex

To sample the binding and unbinding of the HupA-RaiZ duplex to and from ProQ, two purpose-built CVs were used. The first CV, *s*_1_ - is the coordination number between sixteen ProQ interface C*_α_* atoms and the twelve C1^′^ atoms of the duplex (*R*_0_ = 0.8 nm, *n* = 6, *m* = 12), which is near zero when the duplex is free and reaches 15–20 when it is bound. The second CV, *s*_2_ - is the distance between the center of mass of the binding pocket and that of the duplex.

### Enhanced sampling

Free-energy landscapes were explored with OPES-Explore, ^20^ the exploratory variant of the on-the-fly probability enhanced sampling method, as implemented in PLUMED.^33^ For the isolated HupA-RaiZ duplex the DeepTDA coordinate (*s*_1_), and average coordination number (*s*_2_) were biased together, depositing Gaussian kernels every 500 steps (1 ps) with a barrier parameter (*ɛ*) of 30 kJ mol^−1^. An upper wall with a force constant of 300 kJ mol^−1^ nm^−2^ was placed at 3.5 nm on the inter-strand center-of-mass distance to prevents the two RNA strands from moving very far from each other. For the ternary complex, we biased *s*_1_ and *s*_2_ together for 2 *µ*s, using the same Gaussian deposition stride mentioned above. We used *ɛ* = 45 kJ mol^−1^. Kernel widths were adaptive and re-estimated every 1000 steps. Their lower bounds were 0.3 nm for *s*_1_ and 0.05 nm for *s*_2_. Two upper walls with kappa (*κ*) equals to 2000 kJ mol^−1^ nm^−2^ were applied, one on *r* at 5.0 nm to stop the duplex flying away from the ProQ and, one on the inter-strand center-of-mass distance at 2.0 nm to prevent the detachment of the individual RNA from the duplex during its attachment-detachment to and from the protein.

## Results and discussion

### Structural stability and thermodynamics of HupA-RaiZ duplex formation

Two microsecond long unbiased MD simulation of the six-base-pair HupA-–RaiZ duplex reveals that the base pairs are not consistently maintained throughout the simulation. A base pair was considered formed when the shortest donor–acceptor atom distance was below 0.35 nm. By this criterion, the two internal G·C base pairs, HupA G116·RaiZ C137 and HupA C117·RaiZ G136, remained intact throughout the simulation. Other basepairs show fluctuations on the nanosecond timescale, HupA G115·RaiZ C138 is formed 55.5% of the time, HupA A119·RaiZ U134 12.9%, HupA G118·RaiZ C135 7.7 %, and the terminal HupA U120·RaiZ A133 only 2.1 % (Figure 2a). On average the HupA-–RaiZ duplex carries 2.78 of its six pairs, and all six are formed together in just 0.40 % of frames, and this occurs only in first 103 ns (Figure 2b). The inter-strand center-of-mass distance between HupA and RaiZ fluctuated between 0.96 and 1.67 nm, with a mean of 1.28 nm, indicating substantial fluctuations in the relative positioning of the two strands without complete strand separation (Figure 2c).

**Figure 2:**
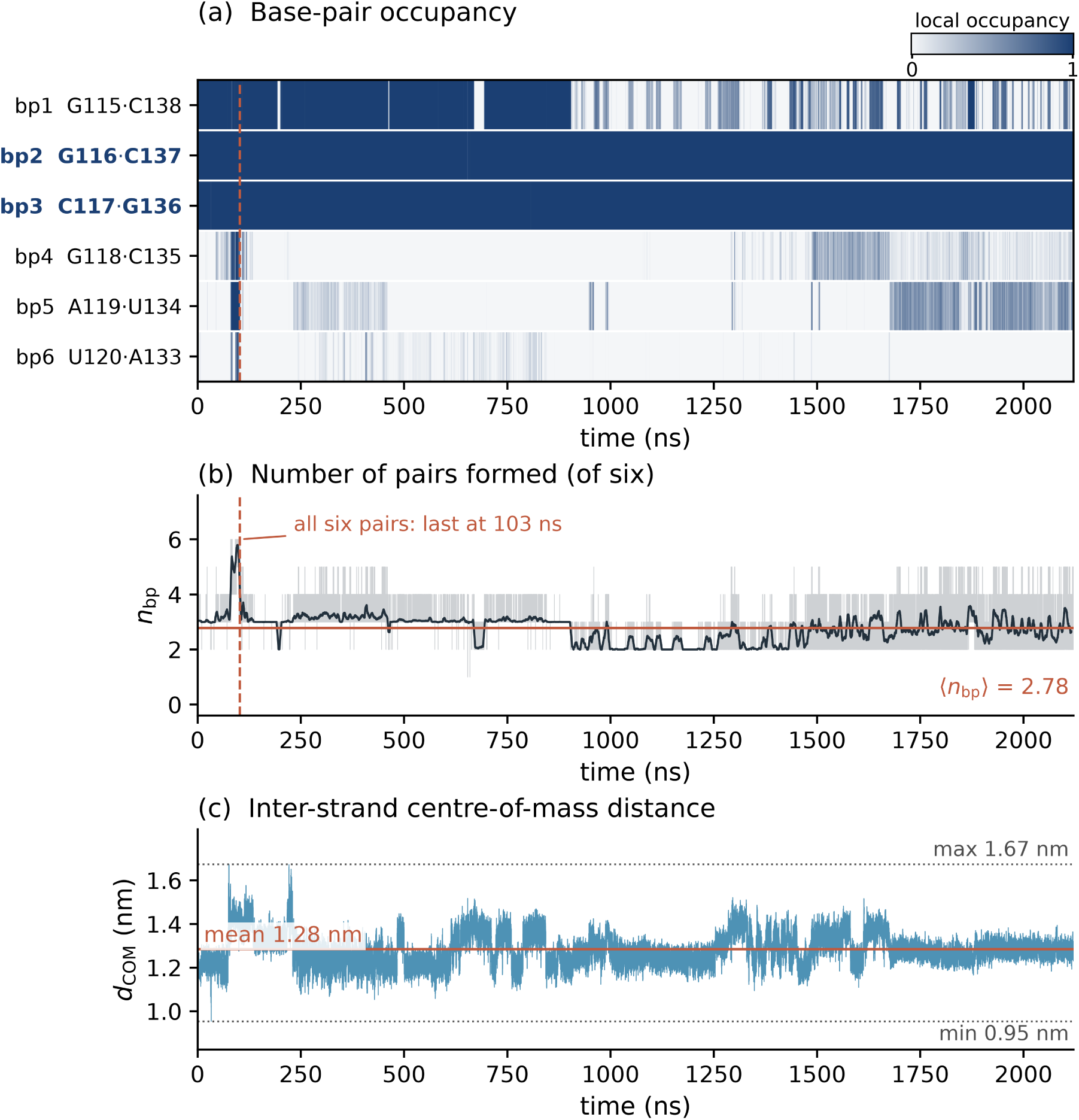
(a) Occupancy of the six pairs; shading is the paired fraction. The interior pairs bp2 and bp3 (bold) are formed in 99.99 % of frames, the others in 55.5, 7.7, 12.9 and 2.1 % (bp1, bp4–bp6). The dashed line marks 102.6 ns, the last frame with all six pairs closed.(b) Number of pairs formed (grey, raw; dark line, 5 ns running mean; horizontal line, mean ⟨*n*_bp_⟩ = 2.78 of six). Three pairs is the modal state (56.8 % of frames); all six occur in 0.40 % and never after 103 ns.(c) Inter-strand centre-of-mass distance, 0.95–1.67 nm about a mean of 1.28 nm throughout: the duplex breathes but the strands never separate.

These results suggest that the HupA—RaiZ duplex is not stabilized by persistent formation of all six base pairs. Instead, its structural integrity is maintained primarily by a two stable G·C base-pair present in the core, while remaining base pairs form and break transiently, and the terminal base pairs are frequently open.

Unbiased MD shows that the HupA-RaiZ duplex is only partially paired. It does not reveal how the strands reach different configurations, or which arrangements the duplex visits when it is free to dissociate and re-pair. To explore this, we carried out an OPES-Explore simulation of the isolated six-base-pair HupA-RaiZ duplex in water (Figure 3a). We biased two CVs, first, *s*_1_, is the output node of a Deep–TDA network trained on twenty inter-strand contact distances (Figure S4). The second, *s*_2_, is the average water coordination number of the sixteen base-pair centres of mass. It reports directly on inter-strand hydration. The reweighted free energy surface shows three main basins (Figure 3b).

**Figure 3:**
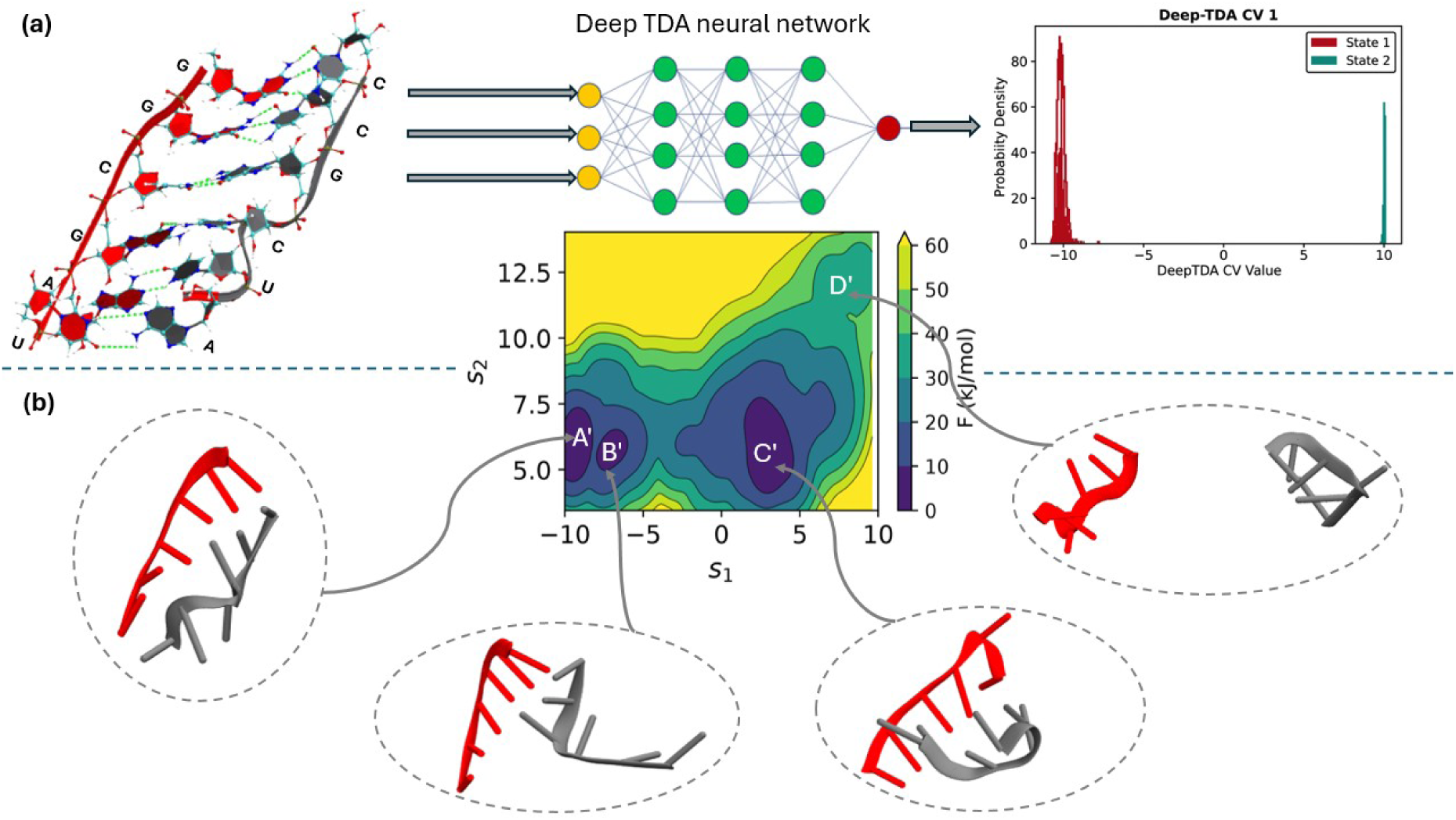
(a) HupA-RaiZ duplex (HupA in red, Raiz in grey) constructed using HDOCK, showing the inter-strand Watson–Crick base pairs used as inputs to the Deep-TDA neural-network CV; the graph shows the Deep-TDA CV values for the bound (red) and completely unbound (green) states, which are targeted to −10 and +10, respectively. (b) Free energy surface obtained from OPES-explore biasing two CVs: the Deep-TDA node (a machine-learned, contact-based CV) and the average water coordination number of the sixteen base-pair centres of mass. Basins A′, B′, C′ and D′ correspond to different metastable states of the RNA duplex, whose structures are shown in the insets.

Basin A′ lies at *s*_1_ = −9.55. It reproduces all nine core Watson–Crick distances at 0.27–0.32 nm (Figure S4a). The reference structure gives 0.29–0.33 nm. A′ is therefore the intact duplex. Basin B′ lies at *s*_1_ = −6.90. It keeps the same core, but the opposite end of the stem is frayed to 2.1–3.2 nm. B′ is the same structure that the unbiased trajectory settles into. The nine core distances correspond to bp1–bp3, and the frayed end to bp4–bp6. The biased and the ∼2 *µ*s unbiased simulations therefore agree by independent routes. Both show that this duplex readily adopts a three-base-pair helix with one end open.

The third basin, C′, lies at *s*_1_ = 2.89 and is different. Here the strands are in close contact (*d*_com_ = 1.07 nm). They are as dehydrated as in the native state. Yet only one of the sixteen base-pair hydrogen bonds is formed, and it is not a native one. The nine core distances have opened to 0.86–1.86 nm. C′ is therefore a misregistered complex. The strands have found each other, but not in the correct conformation. Further we checked whether this picture depends on a single trajectory or on the choice of the second CV. To test this, we ran three OPES replicas simulation of around ∼1 *µ*s each. These biased *s*_1_ together with the inter-strand centre-of-mass distance (Figure S*5*).

All three replicas cross repeatedly between the natively paired and the misregistered arrangement, 9 to 23 times each (Figure S5). In each replica, the strands collapse again and again into the compact, dehydrated and misregistered geometry. They visit it far more often than the correctly paired duplex. However, the free-energy difference between the two states has not converged. We therefore do not quote a free-energy difference between A′ and C′. Our conclusion rests on the structures of the different conformations. Without ProQ, the two strands are repeatedly trapped in a misregistered arrangement. Finding the correct arrangement, rather than bringing the strands together, is the main obstacle to proper duplex formation.

### ProQ recognizes the HupA-RaiZ duplex and forms a conformationally stable complex

#### Unbiased simulations

To completely understand the formation mechanism of the ProQ-HupA-RaiZ ternary complex, we carried out multiple independent unbiased MD simulations. For these simulations, we manually positioned the HupA-RaiZ duplex at distinct distances and different orientation relative to ProQ (Figure 4a), following Path A mention in Figure S2 to achieve the ternary complex). Four of the twelve simulations formed a stable complex (set2, set8, upward, front) with minimum ProQ–RNA duplex distances ranging from 0.15 to 0.20 nm, while other simulations (down, set6, set7) exhibited transitory interactions, and the remaining shorter trajectories failed to provide the ternary complex within the duration of their simulations.

**Figure 4:**
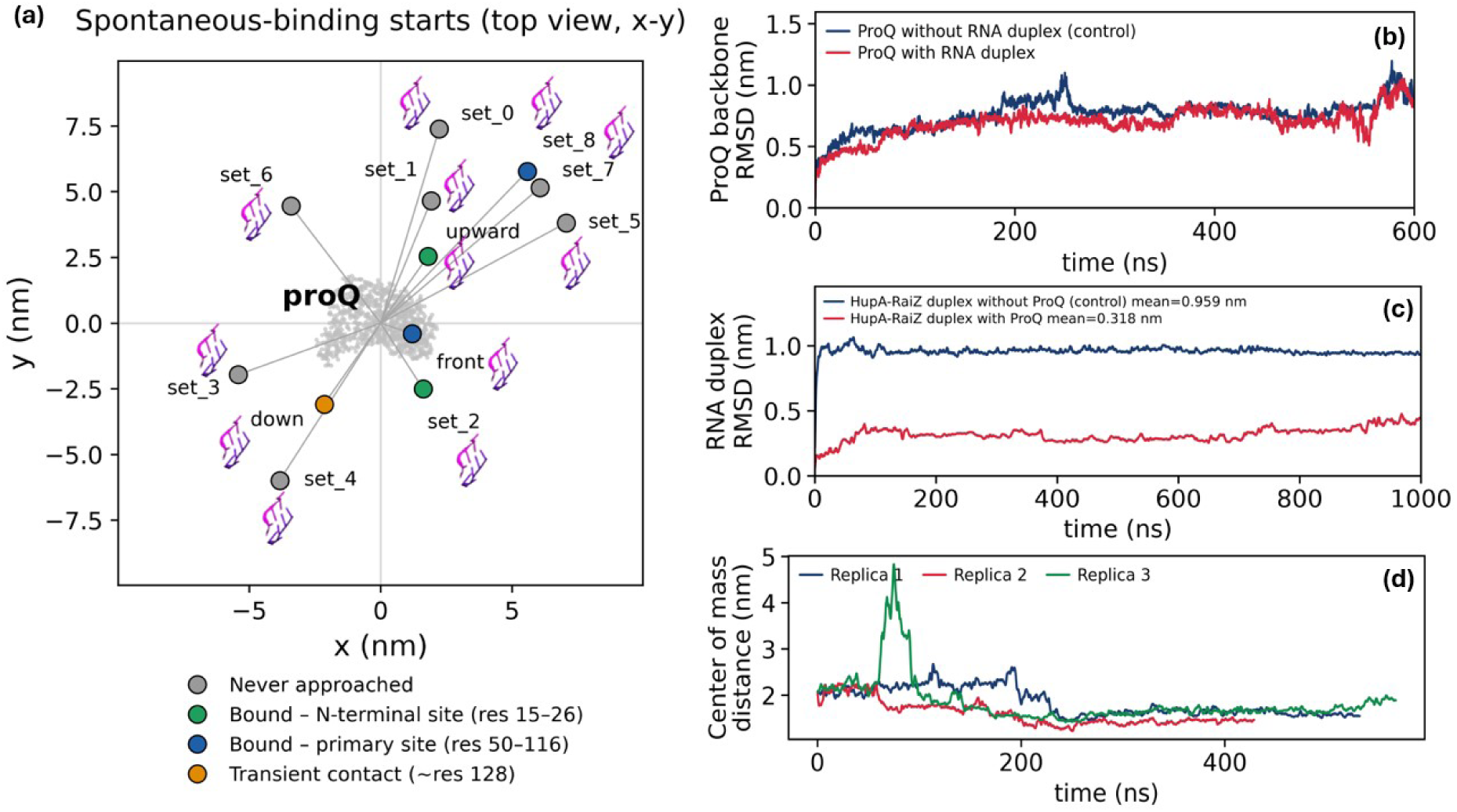
(a) Initial positions of the RNA duplex placed around ProQ, which is fixed at the centre, for the 12 different setups. (b) Backbone RMSD of ProQ in the absence(red) and in the presence (blue) of the RNA duplex. (c) Backbone RMSD of the RNA duplex in the absence (blue) and in the presenc (red) of ProQ. (d) Centre-of-mass distance between ProQ and the RNA duplex for three independent replicas.

In the front simulation (∼1.3 µs), the duplex formed in ∼11 ns and maintained itself attached for the entire length of the simulation. The productive trajectories converged on two electropositive surface patches of the ProQ, the main site occupied for 99% of the ∼1.3-µs long front trajectory, and independently reproduced in set8, starting from a different orientation. This concave binding site consists of Ile36, Phe39, Arg58, Arg62, Thr65, Tyr70, Leu71, Lys75, His95, and His98. A secondary site, set2, independently engaged terminal residues 1–12; Asn3, Gln4, Lys6, Asn8, Lys11. Both patches are rich in Arg, Lys, His exerting electrostatic interactions with the negatively charged RNA phosphate backbone. Each site appears in both independent simulations. This shows that these are real binding surfaces and not a result of the starting positions.

#### Conformation stability of ProQ-HupA-RaiZ ternary complex

We ran three unbiased replica simulations starting from the configurations with the “front” attachment of the duplex to ProQ. In all three replicas, the ternary complex maintain a stable conformation and remain in that state. The protein and RNA duplex backbone RMSDs both reach clear plateaus. (Figure S6) The protein backbone RMSD remains between 0.64 and 0.85 nm (Figure S6a), and the RNA duplex backbone RMSD remains between 0.36 and 0.54 nm (Figure S6b). The whole complex’s RMSD plateaus between 0.82 and 1.09 nm (Figure S6c). The per-residue RMSF of ProQ shows, increased fluctuations of the N-terminal region (residues 15–20). The rest of the protein, including the central and C-terminal regions, exhibit reduced RMSF below 0.3 nm (Figure S7a). This is expected for a folded protein that holds its RNA partner. The protein–RNA interface stays intact throughout the simulation. We counted protein–RNA contacts (RNA duplex heavy atoms within 0.6 nm of ProQ) and interface hydrogen bonds. Both were maintained in all three replicates and no trajectory showed a lasting loss of contacts (Figure S7b). The two replicas follow the same pattern. Initailly only 2–4 hydrogen bonds and 150–200 contacts formed, they peak between 200-400 ns, 10–15 hydrogen bonds and 250–290 contacts were maintained, later it fall to about 5–8 hydrogen bonds at the end of the simulation (Figure S7c). The interface therefore does not simply strengthen with time. It adjusts and settles into a stable but fluctuating contact.

#### ProQ stability upon RNA binding

To separate the effect of the RNA duplex on ProQ from the effect of ProQ on the duplex, we compared each component in the ternary complex with the same component simulated alone. In water, ProQ reached a backbone RMSD of 0.83 ± 0.07 nm after equilibration (about 600 ns). In the ternary complex, ProQ backbone RMSD shows the similar trend as it does in water alone (Figure 4b). In replica simulations its RMSD fluctuations also decrease (Figure S6a). ProQ is therefore already folded and rigid before binding, and binding does not change this. So, it does not need to alter its own conformation to act on the RNA duplex.

#### RNA duplex stability upon binding

ProQ has a strong effect on the RNA duplex. Without ProQ, the HupA-RaiZ duplex has a backbone RMSD of 0.96 ± 0.02 nm over 1 *µ*s, with ProQ in ternary complex the RMSD falls to 0.31 nm (Figure 4c). Across the three replicates, the RMSD over the final 300 ns of each trajectory falls to 0.29–0.54 nm (Figure S6b). This is a reduction of 44–70% relative to the free duplex in every replicate. Without ProQ, the strands are loosely held and keep changing conformation. ProQ therefore acts as a surface that holds the duplex in place and reduces the RNA fluctuations. This agrees with the free-energy analysis of the HupA-RaiZ duplex, which showed that the problem is not weak binding but the strands failing to find the correct arrangement. By fixing the position of the strands, ProQ as an RNA chaperone solves this problem.

We also measured the centre-of-mass distance between ProQ and the RNA (Figure 4d). In all three replicates, it settled at 1.4–1.7 nm within about 250 ns and stayed there. In replica 3, the distance briefly rose above 5 nm between 60 and 95 ns. The *R_g_* and complex RMSD rose at the same time (Figure S6c), so this was one short loosening event. replica 3 then returned to about 1.65 nm, like the others. Together, these results show that ProQ binds the RNA duplex in one stable conformation and keeps the duplex well ordered.

### OPES explore enables conformational space exploration for ProQ-HupA-RaiZ ternary complex

If ternary complex assembly is limited by finding the right orientation and not by binding strength, then ProQ should affect how the RNA approaches and settles on the protein. To follow this process, we ran OPES-Explore simulation on the full ternary system. We biased two collective variables that describe the encounter. The first, *s*_1_, is the coordination number between sixteen interface C*α* atoms of ProQ and the twelve C1′ atoms of the duplex. The second, *s*_2_, is the distance between the centre-of-mass of the ProQ binding pocket and HupA-RaiZ duplex.

Figure 5a, shows all sampled configurations in the (*s*_1_, *s*_2_) plane. The sampling covers the whole encounter. It ranges from a free duplex more than 4 nm away with no contacts to a bound ternary complex with more than twenty contacts. These states are not achieved only once, but visited many times throughout the run, approx 2 µs (Figure S8). We studied how the HupA-RaiZ duplex and ProQ come together to form the ternary complex. Using clustering, we choose four states along the path: A (*s*_1_ = 1.99, *s*_2_ = 2.38 nm), B (*s*_1_ = 4.01, *s*_2_ = 1.90 nm), C (*s*_1_ = 9.60, *s*_2_ = 1.13 nm) and D (*s*_1_ = 17.32, *s*_2_ = 0.99 nm). For each state, we counted how often each protein–RNA duplex interaction appears in all nearby frames. The inter-strand distance stays at 0.98 ± 0.08 nm, so the duplex remains intact.

**Figure 5:**
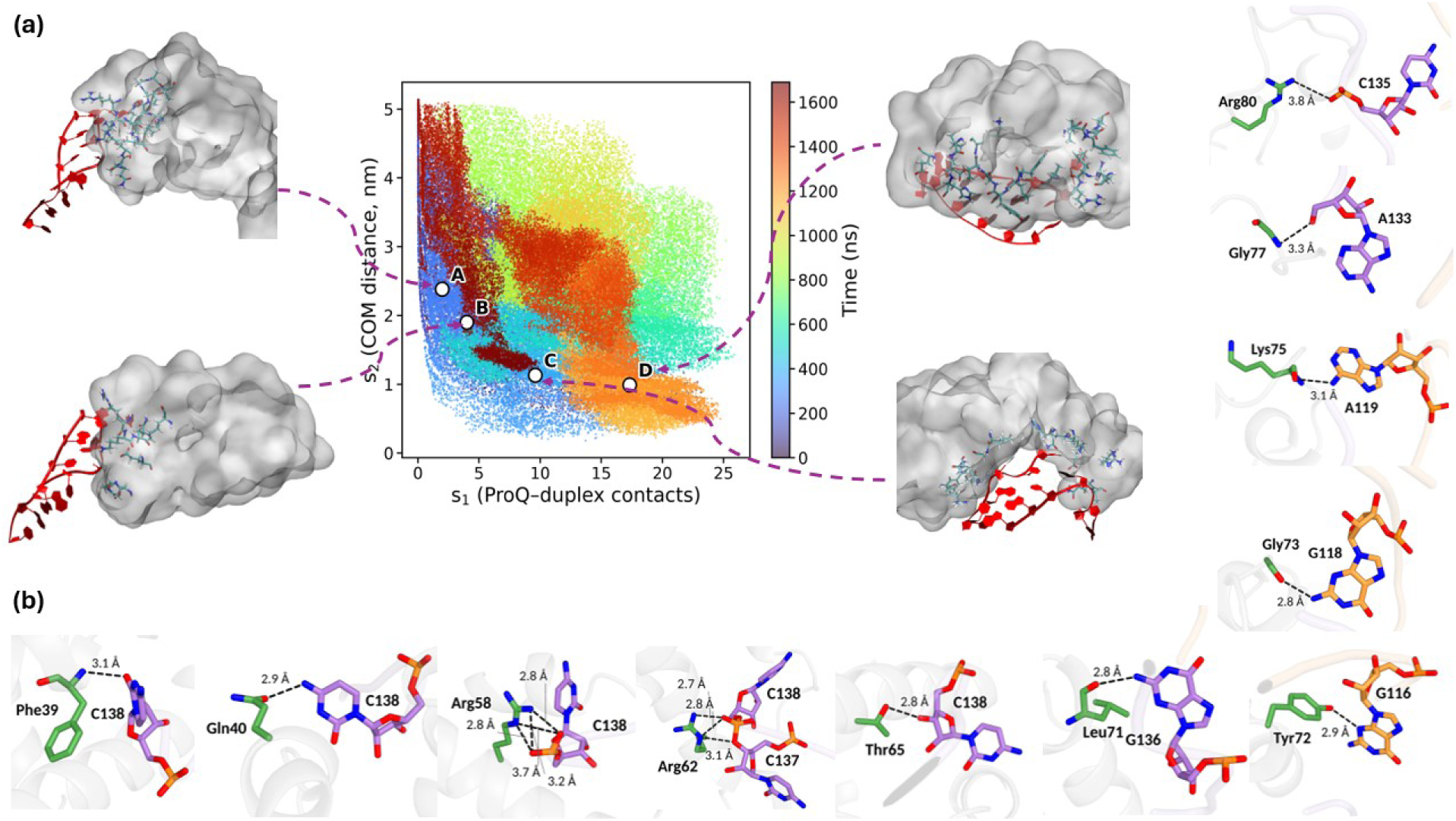
Association of ProQ with the HupA-RaiZ duplex from ∼2.4 *µ*s of OPES-Explore sampling. **(a)** Sampled configurations in the (*s*_1_, *s*_2_) plane are coloured by simulation time. White circles mark states A–D, shown as insets (ProQ, grey surface; duplex, red). **(b)** Key ProQ–duplex interactions in state D. Arg58 and Arg62 form salt bridges with the C138 phosphate. Phe39, Gln40, Thr65, Leu71, Tyr72, Gly73, Lys75, Gly77 and Arg80 form hydrogen bonds. Dashed lines show donor–acceptor distances in Å.

In A, the duplex touches only the edge of the positively charged surface. The contacts are weak and short-lived. Lys101 and Arg100 make occasional hydrogen bonds with G115, G116 and G136. In B, the duplex is 0.48 nm closer and the contacts have doubled. Binding is now steady. Trp68, Lys75 and Arg114 hold the duplex, and Lys75 forms a salt bridge with the C135 phosphate. However, the duplex still sits on the surface, not in the groove.

In C, the duplex has moved another 0.77 nm and is inside the pocket. It is within 0.14 nm of its final position. Arg58 and Arg62 now bind the RNA. They form salt bridges with the C137 and G136 phosphates (58% and 38% of frames). Gln40 hydrogen-bonds to the RaiZ backbone. However, only about half of the final contacts have formed. The duplex is in the right place but not yet in the right orientation.

From C to D, the duplex moves only 0.14 nm closer, but the contacts nearly double, from 9.6 to 17.3. This happens because the duplex turns and shifts inside the pocket. Both arginines move by one nucleotide, from the G136 and C137 phosphates to the C138 phosphate. In C, the duplex touches one side of the groove and in D, it is held along its whole length, this C→D step is the important one. ProQ does not just capture the duplex, it also sets the duplex’s orientation which explains why the bound duplex is more ordered.

State D shows what holds the duplex in the pocket (Figure 5b). Arg58 and Arg62 form salt bridges with the C138 phosphate in about 90% of frames. Arg62 also hydrogen-bond to the C137 O3′(46%). Arg80 adds a weaker salt bridge to the C135 phosphate (31%). Several residues hydrogen-bond to the RaiZ 3′ end. Gln40, Phe39 and Thr65 bind the C138 base and sugar (51–61%), and Leu71 binds G136 (81%). On the HupA strand, Tyr72 binds G116 (82%), Lys75 binds A119 (66%) and Gly73 binds G118 (57%). The RaiZ 3′ end is therefore anchored from several sides, while Tyr72, Gly73 and Lys75 hold the HupA strand in place. A recent study identified Tyr70 as an important residue for RNA binding. ^52^ In our simulations, Tyr70 also lies close to the HupA-RaiZ duplex in state D, at a median distance of about 5 Å.

## Conclusion

This study investigates whether the HupA-RaiZ duplex is intrinsically capable of forming and maintaining a stable structure, and what role ProQ plays in its assembly. HupA-RaiZ duplex remain attached but it fails to maintain all six base pairs. It neither dissociates nor deviates over the unbiased trajectories; one end remain closed through out the trajectory, but the other terminal remains flanking. The free energy surface shows the same, this is because of the free energy of the system, not the sampling limitation, also the most deepest basin is a misregistered complex. Three independent OPES-Explore replicas of ∼1 *µ*s each, biased on *s*_1_ and the inter-strand centre-of-mass distance, support this picture. All three cross repeatedly between the natively paired and the misregistered regions, and in every replica the strands collapse into the same compact, dehydrated, misregistered geometry.

The free-energy difference between the native and misregistered states has not converged across replicas, so this conclusion rests on the structures that are repeatedly sampled. The hydration coordinate elucidates the underlying reason. The majority of desolvation occurs before the formation of the initial base pair, resulting in both strands adhering to a specific geometry before they establish its correct base-pairing. Establishing interaction is simple; establishing the *appropriate* interaction between the correct base-pairs is challenging. This is exactly the issue a chaperone is expected to solve, and our ternary complex simulations indicate that ProQ resolves it.

The spontaneous binding simulation, maintained at a consistent center-of-mass distance between ProQ and HupA-RaiZ duplex. The ProQ RMSD remains same, which indicate no major changes in the protein structure upon binding with the HupA–RaiZ duplex, however HupA-RaiZ duplex backbone RMSD decrease to around fifty percent in its backbone RMSD without ProQ. ProQ does not form additional base pairs. It reduces the effect of the frayed ends, preserving the paired core intact. It provides structural stability, rather than pairing energy. Moreover, in the ternary complex OPES-Explore simulation delineates the binding of HupA-RaiZ duplex to ProQ in two steps. First, the duplex transitions to the electropositive surface state A → B, reaching a proximity of 0.15 nm, while maintaing less than half of its final contacts accurately, yet not properly aligned. The duplex then turns and shifts in the pocket. Its distance from ProQ changes by only 0.14 nm, but the number of contacts doubles.

The search for the right relative orientation, which slows assembly in free water, therefore takes place on the protein surface, with the HupA-RaiZ duplex already bound. A small set of residues controls this step. Arg58 and Arg62 first bind the G136 and C137 phosphates of RaiZ. They then move by one nucleotide to the C138 phosphate, where both hold salt bridges in about 90% of frames. Gln40, Phe39, Thr65 and Leu71 hydrogen-bond to the RaiZ 3′ end and anchor it in the pocket. Tyr72, Gly73 and Lys75 hold the HupA strand in place, and Arg80 adds a weaker salt bridge to C135. Together, these contacts let ProQ set the geometry of the duplex it binds, rather than simply attaching to it.

The present study provides molecular-level insights into HupA–RaiZ duplex formation and ProQ-mediated assembly, while identifying three aspects that warrant further investigation to establish the broader mechanistic picture. First, OPES-explore simulations provide a structural picture of the ternary complex ProQ–HupA–RaiZ formation through the evolution of sampled conformations along the collective variables. Accordingly, our mechanistic interpretation focuses on the sequence and recurrence of these conformational transitions. Quantitative free-energy differences between the individual binding states remain to be established through further convergence of the two-dimensional reweighting. Second, we simulated a short six-base pair duplex, not full-length RNAs. In the cell, ProQ recognizes structured regions of its target RNA, such as terminator hairpins and RNA 3′ ends.^11,53^ The flanking regions of full-length RaiZ and HupA could make extra contacts with ProQ and change how the duplex is positioned. Third, our ProQ model contains only the N-terminal FinO domain (residues 1–119). It lacks the linker and the C-terminal Tudor-like domain.^14^ The linker and C-terminal domain has been associated with RNA binding and chaperone activity of ProQ.^14,19^ It could provide a second RNA-binding surface or help bring the two strands together. More studies of full-length ProQ with longer RNA constructs will be needed to test these effects.

## Supporting Information

The Supporting Information contains sequence conservation anylysis, two convergent route to form the ternary complex, HupA-RaiZ COM analysis on ProQ, contacts descriptors & relative weights, HupA-RaiZ OPES-explore replicas details, ternary complex replicas RMSD & COM distance analysis, Protein RMSF, Protein-RNA contact count & H-bond count plot, and colvar plot for CV for the ternary complex.

## Authors Contributions

TK and SS conceptualized the project. SS carried out simulations, formal analysis, investigation, and wrote the original manuscript. Sachin contributed to setting up the simulations. TK provided financial support, supervised the study, and contributed to the manuscript writing and revision.

## Notes

The authors declare no competing financial interest.

## Acknowledgements

The authors acknowledge IIT Delhi for the research funding and all the necessary facilities. SS thanks IITD for their Ph.D. fellowships. TK thanks the IITD for the seed grant. The authors extend their appreciation to the IITD HPC for the supercomputing facility (DST-FIST)

## References

(1) Crick, F. Central Dogma of Molecular Biology. Nature 1970, 227, 561–563, DOI: 10.1038/227561a0.

(2) Waters, L. S.; Storz, G. Regulatory RNAs in Bacteria. Cell 2009, 136, 615–628, DOI: 10.1016/j.cell.2009.01.043.

(3) Storz, G.; Vogel, J.; Wassarman, K. M. Regulation by Small RNAs in Bacteria: Expanding Frontiers. Mol. Cell 2011, 43, 880–891, DOI: 10.1016/j.molcel.2011.08.022.

(4) Wagner, E. G. H.; Romby, P. Small RNAs in Bacteria and Archaea: Who They Are, What They Do, and How They Do It. Adv. Genet. 2015, 90, 133–208, DOI: 10.1016/bs.adgen.2015.05.001.

(5) Papenfort, K.; Vanderpool, C. K. Target Activation by Regulatory RNAs in Bacteria. FEMS Microbiol. Rev. 2015, 39, 362–378, DOI: 10.1093/femsre/fuv016.

(6) Beisel, C. L.; Storz, G. Base Pairing Small RNAs and Their Roles in Global Regulatory Networks. FEMS Microbiol. Rev. 2010, 34, 866–882, DOI: 10.1111/j.1574-6976.2010.00241.x.

(7) Thomason, M. K.; Storz, G. Bacterial Antisense RNAs: How Many Are There, and What Are They Doing? Annu. Rev. Genet. 2010, 44, 167–188, DOI: 10.1146/annurev-genet-102209-163523.

(8) Vogel, J.; Luisi, B. F. Hfq and Its Constellation of RNA. Nat. Rev. Microbiol. 2011, 9, 578–589, DOI: 10.1038/nrmicro2615.

(9) Smirnov, A.; Förstner, K. U.; Holmqvist, E.; Otto, A.; Günster, R.; Becher, D.; Reinhardt, R.; Vogel, J. Grad-seq Guides the Discovery of ProQ as a Major Small RNA-Binding Protein. Proc. Natl. Acad. Sci. U.S.A. 2016, 113, 11591–11596, DOI: 10.1073/pnas.1609981113.

(10) Wassarman, K. M.; Repoila, F.; Rosenow, C.; Storz, G.; Gottesman, S. Identification of Novel Small RNAs Using Comparative Genomics and Microarrays. Genes Dev. 2001, 15, 1637–1651, DOI: 10.1101/gad.901001.

(11) Holmqvist, E.; Li, L.; Bischler, T.; Barquist, L.; Vogel, J. Global Maps of ProQ Binding In Vivo Reveal Target Recognition via RNA Structure and Stability Control at mRNA 3′ Ends. Mol. Cell 2018, 70, 971–982, DOI: 10.1016/j.molcel.2018.04.017.

(12) Liao, Z.; Smirnov, A. FinO/ProQ-Family Proteins: An Evolutionary Perspective. Biosci. Rep. 2023, 43, BSR20220313, DOI: 10.1042/BSR20220313.

(13) Melamed, S.; Adams, P. P.; Zhang, A.; Zhang, H.; Storz, G. RNA-RNA Interactomes of ProQ and Hfq Reveal Overlapping and Competing Roles. Mol. Cell 2020, 77, 411–425, DOI: 10.1016/j.molcel.2019.10.022.

(14) Gonzalez, G. M.; Hardwick, S. W.; Maslen, S. L.; Skehel, J. M.; Holmqvist, E.; Vogel, J.; Bateman, A.; Luisi, B. F.; Broadhurst, R. W. Structure of the Escherichia coli ProQ RNA-Binding Protein. RNA 2017, 23, 696–711, DOI: 10.1261/rna.060343.116.

(15) Kunte, H. J.; Crane, R. A.; Culham, D. E.; Richmond, D.; Wood, J. M. Protein ProQ Influences Osmotic Activation of Compatible Solute Transporter ProP in Escherichia coli K-12. J. Bacteriol. 1999, 181, 1537–1543, DOI: 10.1128/jb.181.5.1537-1543.1999.

(16) Singh, S.; Kumari, N.; Dutta, T.; Karmakar, T. Understanding RNA Chaperone Activity of ProQ Protein. J. Chem. Inf. Model. 2025, 65, 10400–10407, DOI: 10.1021/acs.jcim.5c00189.

(17) Smirnov, A.; Wang, C.; Drewry, L. L.; Vogel, J. Molecular Mechanism of mRNA Repression in trans by a ProQ-Dependent Small RNA. EMBO J. 2017, 36, 1029–1045, DOI: 10.15252/embj.201696127.

(18) Olejniczak, M.; Storz, G. ProQ/FinO-Domain Proteins: Another Ubiquitous Family of RNA Matchmakers? Mol. Microbiol. 2017, 104, 905–915, DOI: 10.1111/mmi.13679.

(19) Chaulk, S. G.; Smith-Frieday, M. N.; Arthur, D. C.; Culham, D. E.; Edwards, R. A.; Soo, P.; Frost, L. S.; Keates, R. A. B.; Glover, J. N. M.; Wood, J. M. ProQ Is an RNA Chaperone That Controls ProP Levels in Escherichia coli. Biochemistry 2011, 50, 3095–3106, DOI: 10.1021/bi101683a.

(20) Invernizzi, M.; Parrinello, M. Rethinking Metadynamics: From Bias Potentials to Probability Distributions. J. Phys. Chem. Lett. 2020, 11, 2731–2736, DOI: 10.1021/acs.jpclett.0c00497.

(21) Bonati, L.; Rizzi, V.; Parrinello, M. Data-Driven Collective Variables for Enhanced Sampling. J. Phys. Chem. Lett. 2020, 11, 2998–3004, DOI: 10.1021/acs.jpclett.0c00535.

(22) Abraham, M. J.; Murtola, T.; Schulz, R.; Páll, S.; Smith, J. C.; Hess, B.; Lindahl, E. GROMACS: High Performance Molecular Simulations through Multi-Level Parallelism from Laptops to Supercomputers. SoftwareX 2015, 1–2, 19–25, DOI: 10.1016/j.softx.2015.06.001.

(23) Blattner, F. R. et al. The Complete Genome Sequence of Escherichia coli K-12. Science 1997, 277, 1453–1462, DOI: 10.1126/science.277.5331.1453.

(24) Altschul, S. F.; Gish, W.; Miller, W.; Myers, E. W.; Lipman, D. J. Basic Local Alignment Search Tool. J. Mol. Biol. 1990, 215, 403–410, DOI: 10.1016/S0022-2836(05)80360-2.

(25) Camacho, C.; Coulouris, G.; Avagyan, V.; Ma, N.; Papadopoulos, J.; Bealer, K.; Madden, T. L. BLAST+: Architecture and Applications. BMC Bioinformatics 2009, 10, 421, DOI: 10.1186/1471-2105-10-421.

(26) Lorenz, R.; Bernhart, S. H.; Höner zu Siederdissen, C.; Tafer, H.; Flamm, C.; Stadler, P. F.; Hofacker, I. L. ViennaRNA Package 2.0. Algorithms Mol. Biol. 2011, 6, 26, DOI: 10.1186/1748-7188-6-26.

(27) Turner, D. H.; Mathews, D. H. NNDB: The Nearest Neighbor Parameter Database for Predicting Stability of Nucleic Acid Secondary Structure. Nucleic Acids Res. 2010, 38, D280–D282, DOI: 10.1093/nar/gkp892.

(28) McCaskill, J. S. The Equilibrium Partition Function and Base Pair Binding Probabilities for RNA Secondary Structure. Biopolymers 1990, 29, 1105–1119, DOI: 10.1002/bip.360290621.

(29) Popenda, M.; Szachniuk, M.; Antczak, M.; Purzycka, K. J.; Lukasiak, P.; Bartol, N.; Blazewicz, J.; Adamiak, R. W. Automated 3D Structure Composition for Large RNAs. Nucleic Acids Res. 2012, 40, e112, DOI: 10.1093/nar/gks339.

(30) Dominguez, C.; Boelens, R.; Bonvin, A. M. J. J. HADDOCK: A Protein–Protein Docking Approach Based on Biochemical or Biophysical Information. J. Am. Chem. Soc. 2003, 125, 1731–1737, DOI: 10.1021/ja026939x.

(31) Honorato, R. V.; Koukos, P. I.; Jiménez-García, B.; Tsaregorodtsev, A.; Verlato, M.; Giachetti, A.; Rosato, A.; Bonvin, A. M. J. J. Structural Biology in the Clouds: The WeNMR-EOSC Ecosystem. Front. Mol. Biosci. 2021, 8, 729513, DOI: 10.3389/fmolb.2021.729513.

(32) Gonzalez, G. M.; Hardwick, S. W.; Maslen, S. L.; Skehel, J. M.; Holmqvist, E.; Vogel, J.; Bateman, A.; Luisi, B. F.; Broadhurst, R. W. Structure of the Escherichia coli ProQ RNA-Binding Protein. RNA 2017, 23, 696–711, DOI: 10.1261/rna.060343.116.

(33) Tribello, G. A.; Bonomi, M.; Branduardi, D.; Camilloni, C.; Bussi, G. PLUMED 2: New feathers for an old bird. Computer Physics Communications 2014, 185, 604–613.

(34) The PLUMED consortium Promoting Transparency and Reproducibility in Enhanced Molecular Simulations. Nat. Methods 2019, 16, 670–673, DOI: 10.1038/s41592-019-0506-8.

(35) Hornak, V.; Abel, R.; Okur, A.; Strockbine, B.; Roitberg, A.; Simmerling, C. Comparison of Multiple Amber Force Fields and Development of Improved Protein Backbone Parameters. Proteins 2006, 65, 712–725, DOI: 10.1002/prot.21123.

(36) Best, R. B.; Hummer, G. Optimized Molecular Dynamics Force Fields Applied to the Helix–Coil Transition of Polypeptides. J. Phys. Chem. B 2009, 113, 9004–9015, DOI: 10.1021/jp901540t.

(37) Lindorff-Larsen, K.; Piana, S.; Palmo, K.; Maragakis, P.; Klepeis, J. L.; Dror, R. O.; Shaw, D. E. Improved Side-Chain Torsion Potentials for the Amber ff99SB Protein Force Field. Proteins 2010, 78, 1950–1958, DOI: 10.1002/prot.22711.

(38) Pérez, A.; Marchán, I.; Svozil, D.; Šponer, J.; Cheatham, T. E.; Laughton, C. A.; Orozco, M. Refinement of the AMBER Force Field for Nucleic Acids: Improving the Description of *α*/*γ* Conformers. Biophys. J. 2007, 92, 3817–3829, DOI: 10.1529/biophysj.106.097782.

(39) Zgarbová, M.; Otyepka, M.; Šponer, J.; Mládek, A.; Banáš, P.; Cheatham, T. E.; Jurečka, P. Refinement of the Cornell et al. Nucleic Acids Force Field Based on Reference Quantum Chemical Calculations of Glycosidic Torsion Profiles. J. Chem. Theory Comput. 2011, 7, 2886–2902, DOI: 10.1021/ct200162x.

(40) Berendsen, H. J. C.; Grigera, J. R.; Straatsma, T. P. The Missing Term in Effective Pair Potentials. J. Phys. Chem. 1987, 91, 6269–6271, DOI: 10.1021/j100308a038.

(41) Joung, I. S.; Cheatham, T. E. Determination of Alkali and Halide Monovalent Ion Parameters for Use in Explicitly Solvated Biomolecular Simulations. J. Phys. Chem. B 2008, 112, 9020–9041, DOI: 10.1021/jp8001614.

(42) Hockney, R. W.; Goel, S. P.; Eastwood, J. W. Quiet High-Resolution Computer Models of a Plasma. J. Comput. Phys. 1974, 14, 148–158, DOI: 10.1016/0021-9991(74)90010-2.

(43) Hess, B.; Bekker, H.; Berendsen, H. J. C.; Fraaije, J. G. E. M. LINCS: A Linear Constraint Solver for Molecular Simulations. J. Comput. Chem. 1997, 18, 1463–1472, DOI: 10.1002/(SICI)1096-987X(199709)18:12<1463::AID-JCC4>3.0.CO;2-H.

(44) Hess, B. P-LINCS: A Parallel Linear Constraint Solver for Molecular Simulation. J. Chem. Theory Comput. 2008, 4, 116–122, DOI: 10.1021/ct700200b.

(45) Páll, S.; Hess, B. A Flexible Algorithm for Calculating Pair Interactions on SIMD Architectures. Comput. Phys. Commun. 2013, 184, 2641–2650, DOI: 10.1016/j.cpc.2013.06.003.

(46) Darden, T.; York, D.; Pedersen, L. Particle Mesh Ewald: An *N* · log(*N*) Method for Ewald Sums in Large Systems. J. Chem. Phys. 1993, 98, 10089–10092, DOI: 10.1063/1.464397.

(47) Essmann, U.; Perera, L.; Berkowitz, M. L.; Darden, T.; Lee, H.; Pedersen, L. G. A Smooth Particle Mesh Ewald Method. J. Chem. Phys. 1995, 103, 8577–8593, DOI: 10.1063/1.470117.

(48) Parrinello, M.; Rahman, A. Polymorphic transitions in single crystals: A new molecular dynamics method. Journal of Applied Physics 1981, 52, 7182–7190, DOI: 10.1063/1.328693.

(49) Trizio, E.; Parrinello, M. From Enhanced Sampling to Reaction Profiles. The Journal of Physical Chemistry Letters 2021, 12, 8621–8626, DOI: 10.1021/acs.jpclett.1c02317, DeepTDA.

(50) Bonati, L.; Trizio, E.; Rizzi, A.; Parrinello, M. A Unified Framework for Machine Learning Collective Variables for Enhanced Sampling Simulations: mlcolvar. J. Chem. Phys. 2023, 159, 014801, DOI: 10.1063/5.0156343.

(51) Paszke, A. et al. PyTorch: An Imperative Style, High-Performance Deep Learning Library. Advances in Neural Information Processing Systems 32. 2019; pp 8024–8035.

(52) Zhou, Z.; Prévost, K.; Carrier, M.-C.; El Ashry, N.; Mu, J. H.; Valle, C. D. V.; Park, S.; Guzman, A.; Massé, E.; Fei, J. Structural dependence of ProQ-mRNA interactions in live bacterial cells. Communications Biology 2025, 8, 1780, DOI: 10.1038/s42003-025-09145-x.

(53) Stein, E. M.; Kwiatkowska, J.; Basczok, M. M.; Gravel, C. M.; Berry, K. E.; Olejniczak, M. Determinants of RNA Recognition by the FinO Domain of the Escherichia coli ProQ Protein. Nucleic Acids Res. 2020, 48, 7502–7519, DOI: 10.1093/nar/gkaa497.

