## Supplementary Information for "Unraveling HupA-RaiZ RNA Duplex Recognition and Stabilization by ProQ Using Molecular Dynamics and Enhanced Sampling Simulations"

E-mail: tkarmakar@chemistry.iitd.ac.in


,

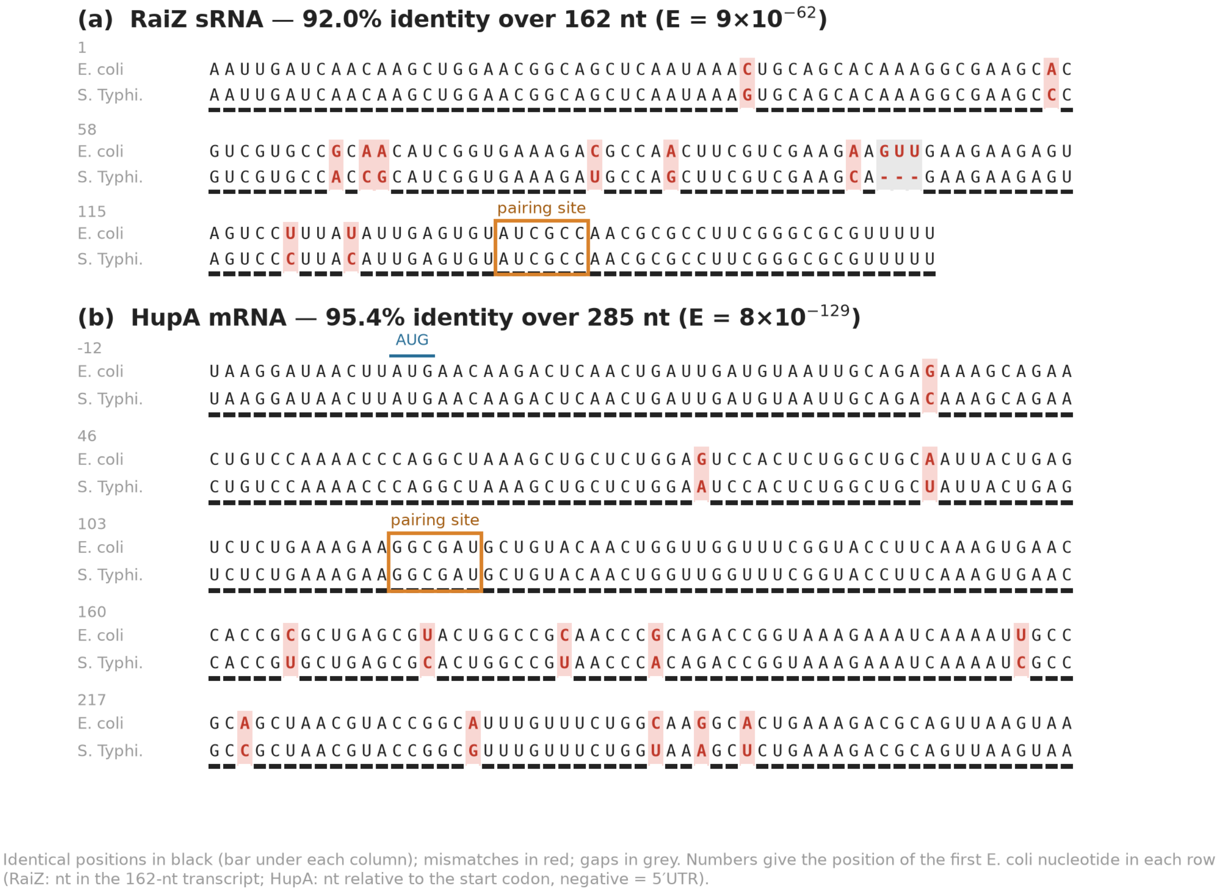


Figure S1: **The RaiZ–HupA pairing region is conserved between *E. coli* and *Salmonella*.** Pairwise alignment of the sequences from *E. coli* K-12 MG1655 and *S. enterica* Typhimurium LT2. **(a)** RaiZ (162 nt): 92.0% identity, $E = 9 \times 10^{-62}$. **(b)** HupA (12-nt 5′UTR and 273-nt coding sequence): 95.4% identity, $E = 8 \times 10^{-129}$. Bars under the alignment mark identical positions, mismatches are shown in red and gaps in grey. The orange boxes mark the six-nucleotide pairing site (RaiZ A133–C138, HupA G115–U120), which is identical in both species. The HupA start codon (AUG) is marked. Numbers at the start of each row give the position of the first *E. coli* nucleotide in that row (HupA: relative to the start codon; negative values are 5′UTR).

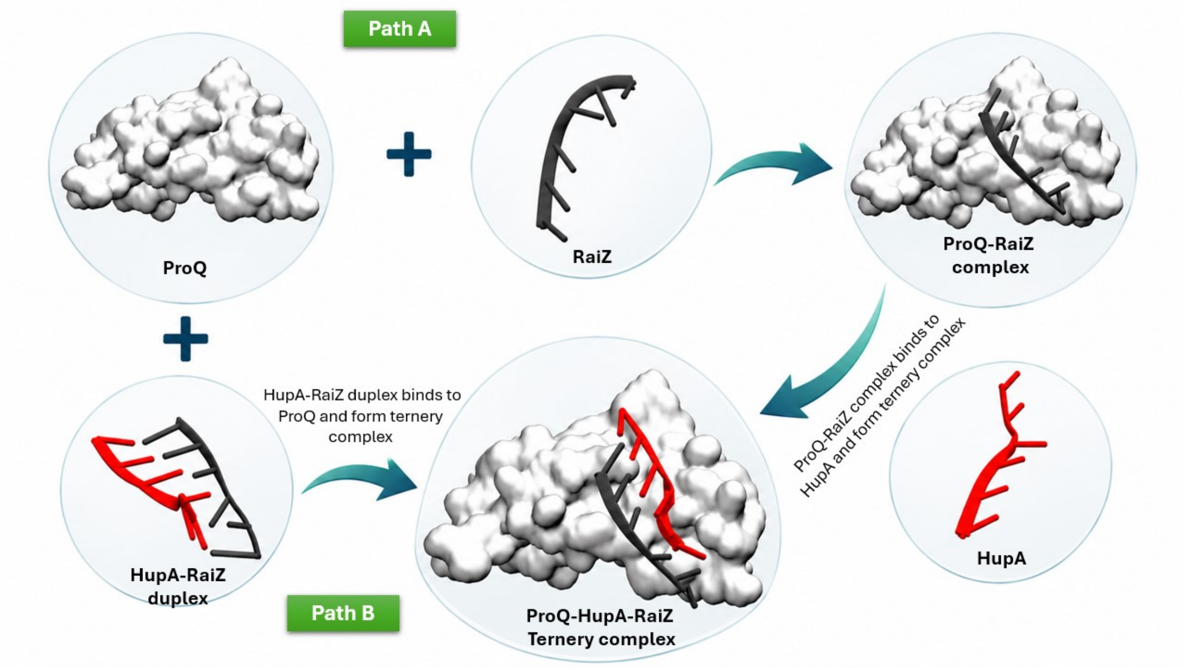


Figure S2: Convergent routes to the ProQ–HupA-RaiZ ternary complex. (Path A) ProQ binds the preformed RaiZ–HupA duplex. (Path B) ProQ binds RaiZ first, and the resulting binary complex subsequently captures hupA. ProQ, white surface; RaiZ, grey; HupA, red. Because both pathways yield the same ternary complex, starting simulations from the preformed duplex is a valid strategy for overcoming the timescale limitation of unbiased MD.

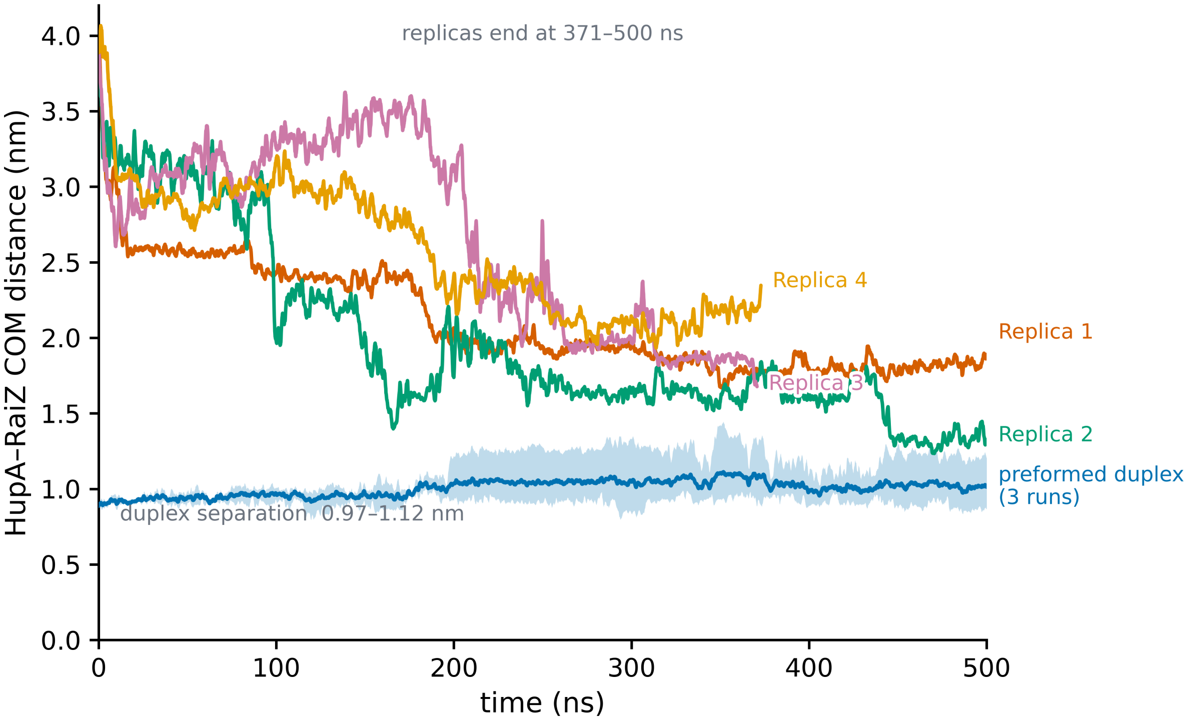


Figure S3: HupA–RaiZ centre-of-mass separation on the ProQ surface. Blue: mean of the three preformed-duplex simulations, in which the duplex maintains a separation of 0.97–1.12 nm. Coloured lines: four independent replicas with the strands pulled apart and released, each starting at $\sim$3.9 nm. All four replicas approach the duplex separation, reaching 1.46–2.11 nm over the final 100 ns without plateauing, showing that spontaneous association is slower than the accessible timescale — the reason the ternary complex was built from a preformed duplex through path A.

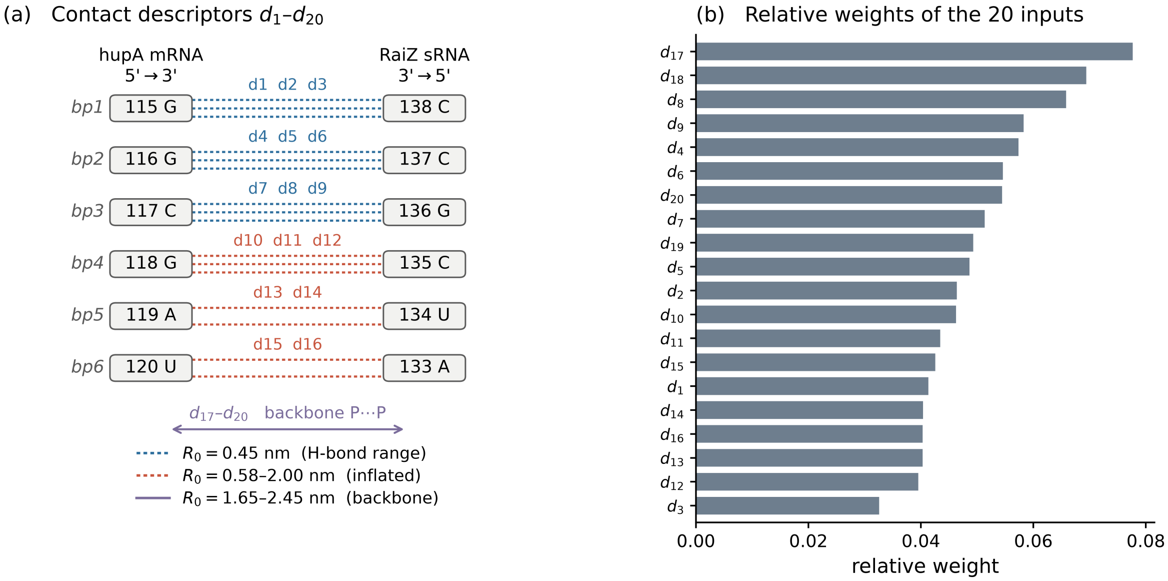



Figure S4: Definition of the Deep-TDA collective variable for the HupA–RaiZ duplex. (a) The twenty contact descriptors used as inputs, shown on the six–base-pair duplex (*hupA* G115–U120 with RaiZ A133–C138). Each uses a rational switching function with $n = 6$, $m = 10$. $d_1$–$d_9$ are the donor–acceptor contacts of the three interior pairs at $R_0 = 0.45$ nm, the hydrogen-bonding range; $d_{10}$–$d_{16}$ cover bp4–bp6 with larger $R_0$ (0.58–2.00 nm) so that they remain responsive as those pairs open; $d_{17}$–$d_{20}$ are inter-strand backbone P$\cdots$P distances ($R_0 = 1.65$–$2.45$ nm). (b) Relative weight of each input in the trained Deep-TDA network.

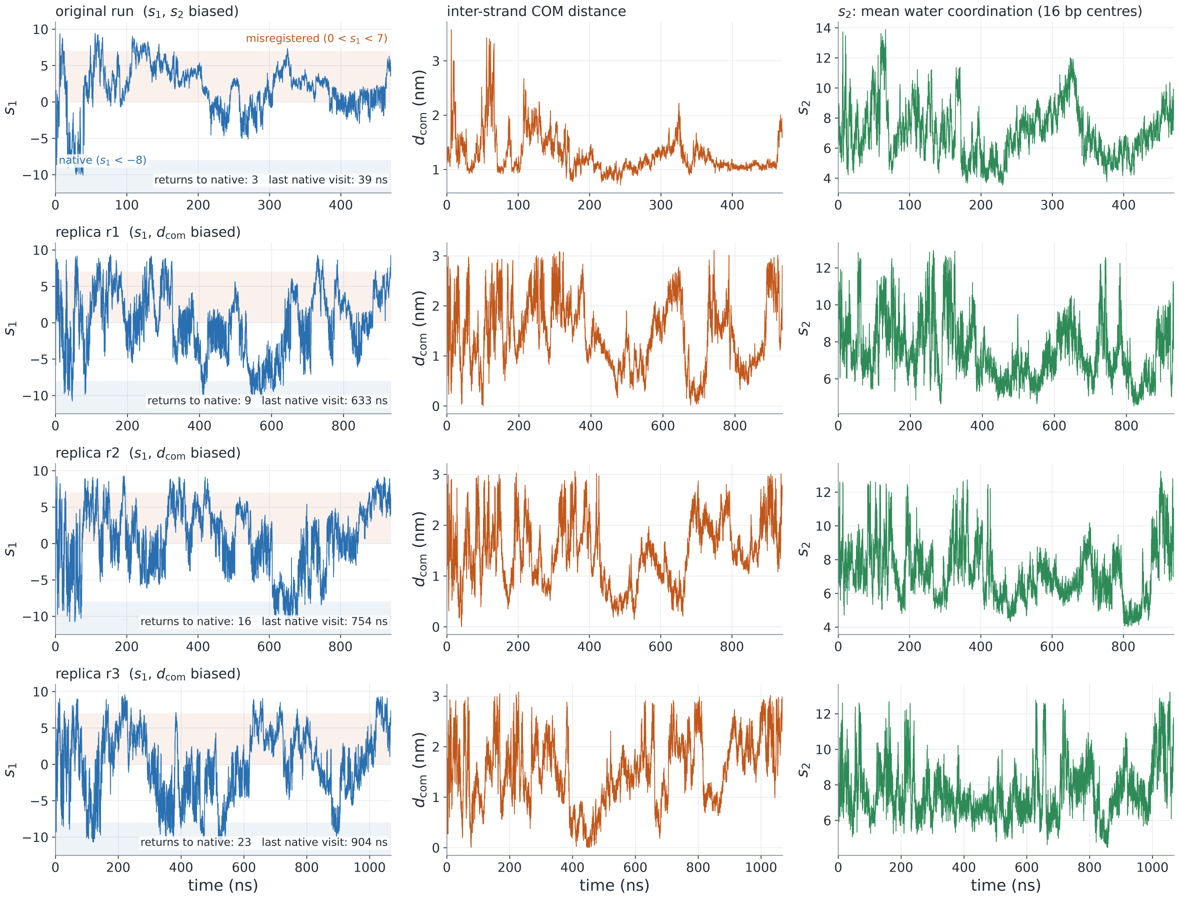



Figure S5: Time evolution of the collective variables in the OPES-Explore simulations of the isolated HupA–RaiZ duplex. Rows: the original run biased on $s_1$ and $s_2$ (top), and three replicas biased on $s_1$ and $d_{\mathrm{com}}$ (r1–r3). Columns: the Deep-TDA coordinate $s_1$, the inter-strand centre-of-mass distance $d_{\mathrm{com}}$, and the average water coordination number of the sixteen base-pair centres ($s_2$). Shaded bands mark the natively paired ($s_1 < -8$, blue) and misregistered ($0 < s_1 < 7$, orange) regions. The number of returns to the native region and the time of the last native visit are given in each $s_1$ panel.

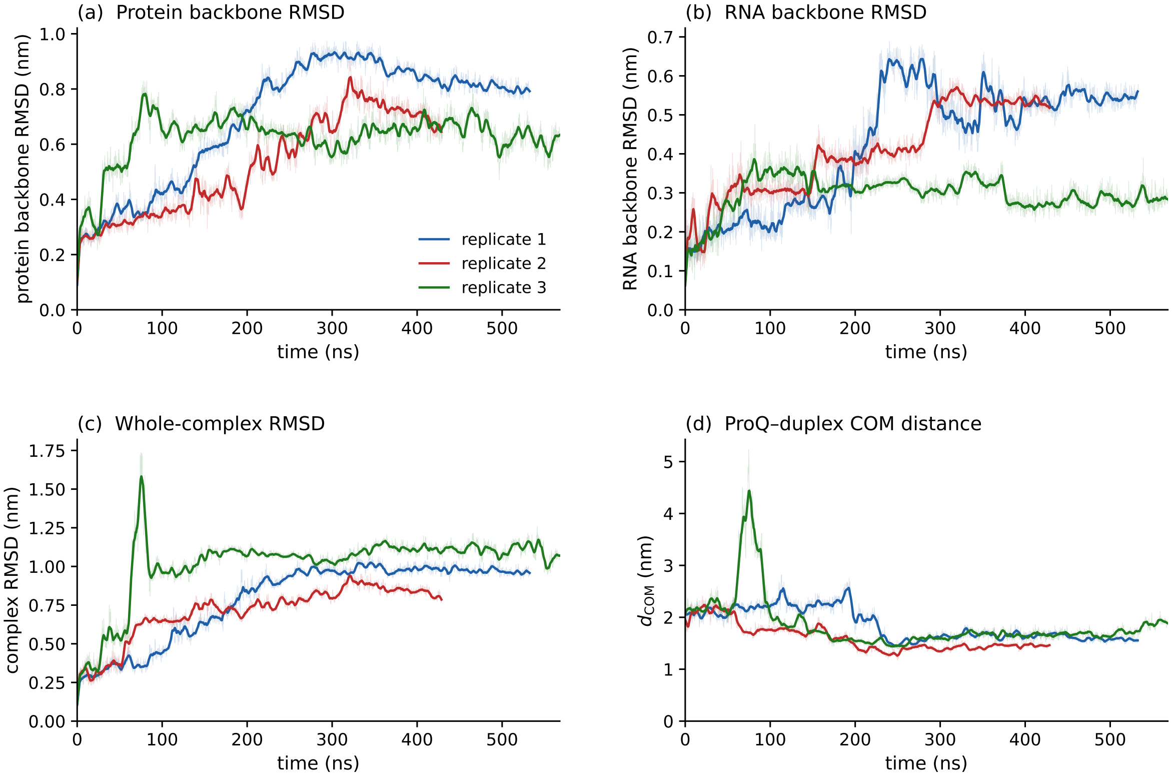


Figure S6: The bound ProQ–HupA-RaiZ complex reaches a single stable geometry in three independent replicates. Replicates 1–3 (532, 429 and 568 ns) are shown in blue, red and green. All RMSD values are referenced to the first frame of each run. (a) Protein backbone RMSD, and (b) RNA backbone RMSD. Both plateau after roughly 300 ns, at 0.61–0.86 nm and 0.29–0.54 nm respectively over the final 300 ns. (c) Whole-complex RMSD, 0.80–1.10 nm over the same window. d) Distance between the centres-of-mass of ProQ and the duplex. After an initial approach the three replicates converge to 1.47–1.69 nm and hold there, varying by no more than 0.13 nm. The excursion in replicate 3 near 75 ns, visible in (c) and (d), is a transient detachment to 4.4 nm from which the complex re-forms.

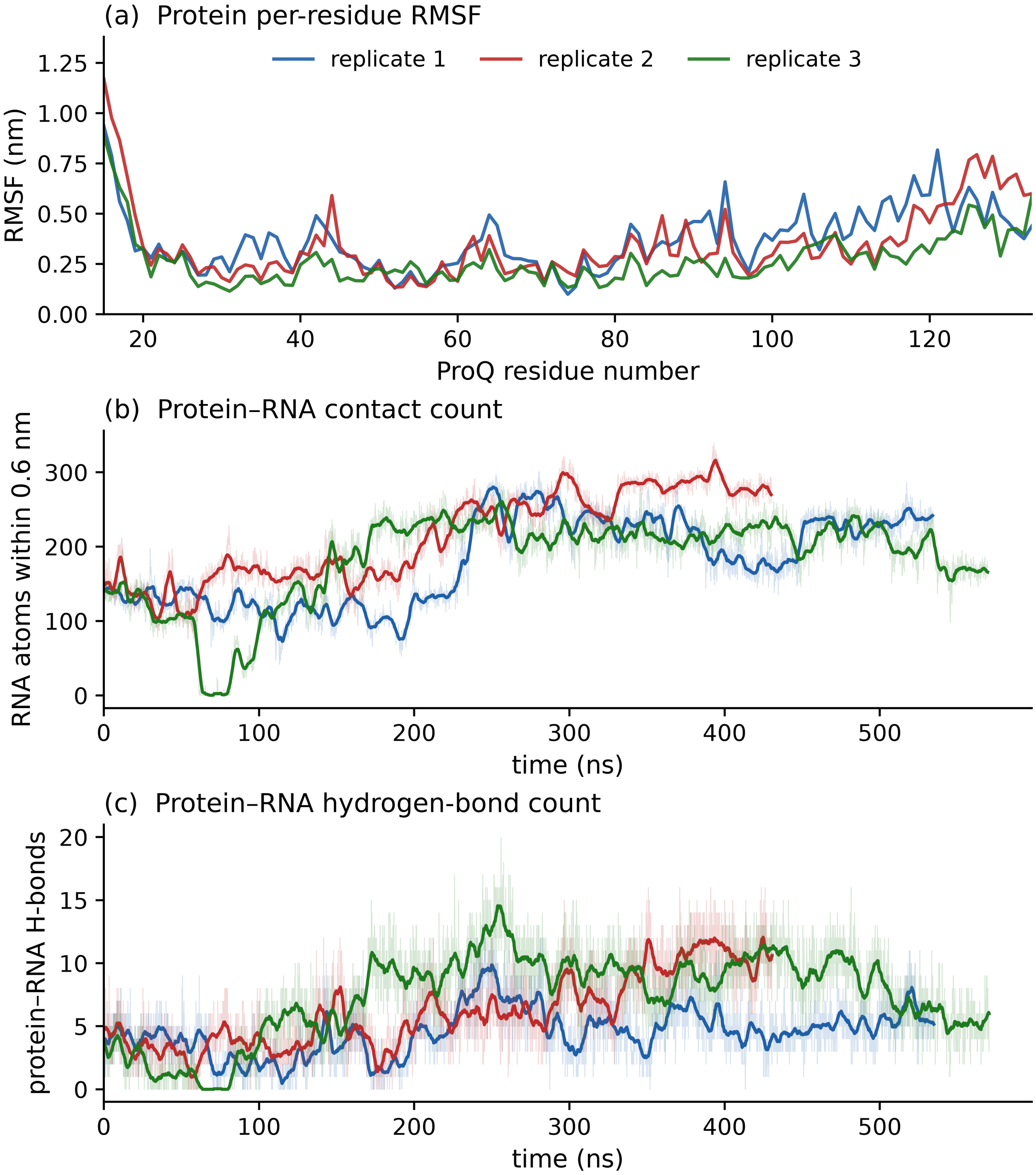


Figure S7: The ProQ–HupA-RaiZ complex is stable across three independent replicates. Replicates 1–3 (534, 430 and 570 ns) are shown in blue, red and green throughout. (a) Per-residue backbone RMSF of ProQ. The core (residues 25–115) fluctuates by 0.21–0.31 nm (median per replicate) in all three, with the elevated values confined to the chain termini. (b) Number of RNA atoms within 0.6 nm of ProQ and (c) number of protein–RNA hydrogen bonds.

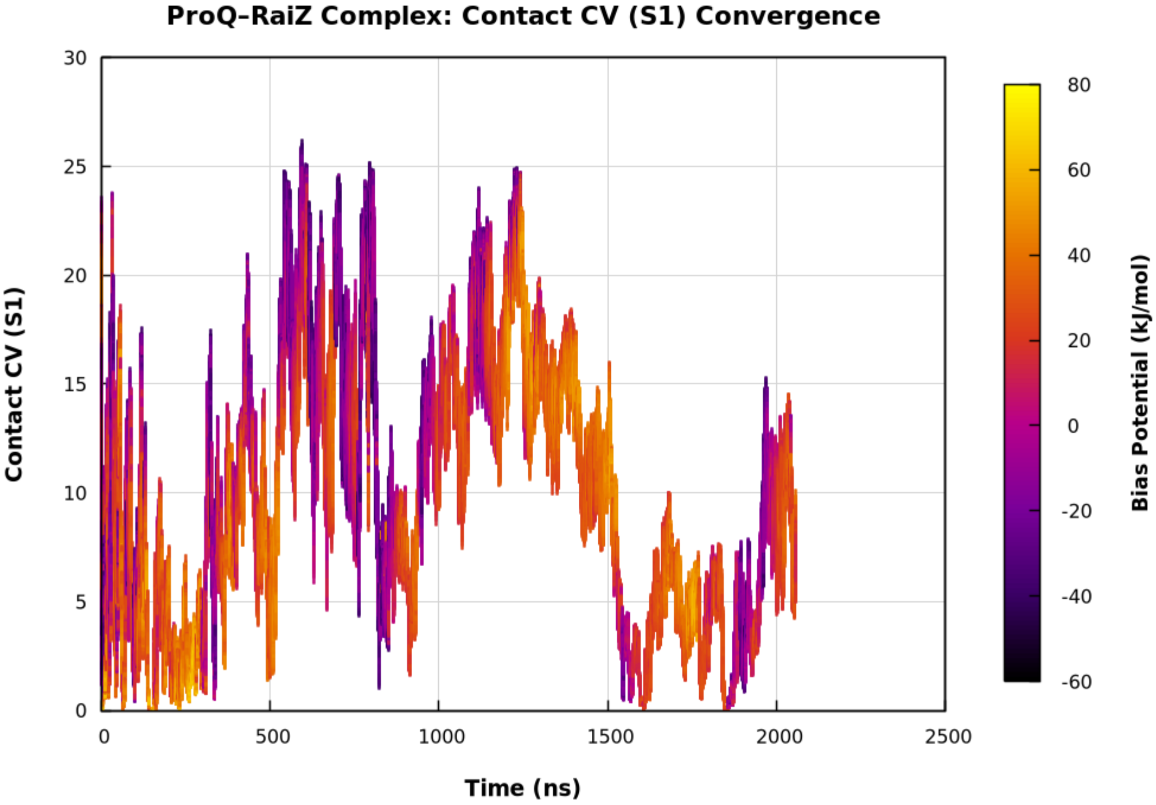


Figure S8: Colvar plot for ProQ-HupA-Raiz ternery complex over 2 microsecond
